# *Babesia* and *Theileria* surveillance in human beings, wildlife, pet dogs and pastured livestock in northern China

**DOI:** 10.64898/2026.12.08.772195

**Authors:** Yaxin Peng, Jiyuan Wu, Haonan Chen, Nueraihemaiti Maihemuti, Zhanfeiyang Wei, Runyang Li, Quan Liu, Yuanzhi Wang, Wenbo Tan

## Abstract

**Background:** Piroplasm, belonging to haemoprotozoa, are widely prevalent in humans, domestic animals and wildlife worldwide. The aim of the present study was to determine the prevalence of piroplasm in tick-bitten patients, shepherds, pet dogs, pastured livestock and wildlife in northern China.

**Methodology:** During 2018-2026, a total of 1362 samples were collected, including 181 blood samples from tick-bitten patients (n = 93) and shepherds (n = 88), 1,108 visceral samples of wildlife (107 bats, 152 pikas, 408 wild rodents, 425 reptiles, 5 marbled polecats, 3 Mongolian gazelles, 4 wild boars, 3 red foxes and 1 Asian badger), and 10 pet dogs, 63 pastured livestock (35 sheep and 28 horses). All samples were obtained from Xinjiang Uygur Autonomous Region (XUAR), Inner Mongolia Autonomous Region (IMAR) and Gansu Province, northern China. The identification of each animal species was based on morphological characteristics and mitochondrial gene amplification. Detection of piroplasm species was performed by amplifying part of the small subunit (*18S*) *rRNA* gene. The *cox1* gene was used to validate the partial PCR positive results.

**Principal findings:** The samples were collected from 25 mammals and 9 reptiles. In these samples, the average rate of infection with piroplasm species was 14.02% (191/1,362). In total, 19 piroplasm species were identified, including 14 *Babesia* species and 5 *Theileria* species, such as *Babesia caballi*, *Babesia microti*, *Babesia* cf. *microti*, *Babesia occultans*, *Babesia* sp. badger type B, *Babesia* sp. cattle/Sivas, *Babesia* sp. marbled polecat, *Babesia* sp. venatorum, *Babesia venatorum*, *Babesia vesperuginis*, *Babesia vogeli*, *Theileria annulata*, *Theileria lestoquardi*, *Theileria* sp. Kalecik, 3 clade-independent *Babesia* species and 2 clade-independent *Theileria* species.

**Conclusions:** A total of 19 piroplasm species (including 14 reported species and 5 newly found species or Candidatus species) were identified by screening 1,362 samples, which belonged to 34 host species, including human beings, wildlife, pet dogs and pastured livestock. Overall, 14 *Babesia* species and 5 *Theileria* species were confirmed. Among them, *Babesia venatorum* (*Babesia* sp. venatorum), *Babesia* sp. badger type B, *Theileria annulata* and *Theileria* sp. were detected in blood samples of tick-bitten patients or shepherds. Multiple new records were found in surveillance of *Babesia* and *Theileria* in wildlife (e.g., *Babesia occultans* in Mongolian pikas, *Theileria annulata* in yellow steppe lemming, and *Babesia vogeli* in lizards).

**Author summary:** *Babesia* and *Theileria* are tick-borne protozoan parasites that invade the red blood cells of humans and a wide range of animals. At least 105 *Babesia* species have been described worldwide. Xinjiang Uygur Autonomous Region (XUAR), Inner Mongolia Autonomous Region (IMAR) and Gansu Province lie in northern China, and together cover approximately 3.2737 million km^2^. The region is rich in terrestrial wildlife resources and harbors unique species that sustain a diverse host community of humans, small mammals, reptiles, carnivores, livestock and ticks. This ecological complexity, together with mixed-grazing practices that bring people and animals into close contact, elevates the local risk of tick exposure. However, the prevalence and diversity of *Babesia* and *Theileria* in this region remain poorly defined. In this study, we screened 1,362 samples collected from XUAR, IMAR and Gansu Province, including 181 blood samples from tick-bitten patients (n = 93) and shepherds (n = 88), 1,108 visceral samples of wildlife (107 bats, 152 pikas, 408 wild rodents, 425 reptiles, 5 marbled polecats, 3 Mongolian gazelles, 4 wild boars, 3 red foxes and 1 Asian badger), and 10 pet dogs, 63 pastured livestock (35 sheep and 28 horses). We detected piroplasm in 14.02% (191/1,362) of samples and identified 19 species, comprising 14 *Babesia* and 5 *Theileria* species. *Babesia venatorum*, *Babesia* sp. badger type B, *Theileria annulata* and *Theileria* sp. were detected in tick-bitten patients or shepherds. Several new records were documented, such as *Babesia occultans* in Mongolian pikas and *Babesia vogeli* in lizards. These findings expand piroplasm range and geographic distribution among humans, domestic animals and wildlife in this region.

## Introduction

Piroplasm belongs to the phylum Apicomplexa, class Sporozoa, and order Piroplasmida. The genera *Babesia* and *Theileria* belong to the order Piroplasmida. Both Babesiosis and Theileriosis are typical tick-borne zoonoses, caused by the parasitism of protozoa in the erythrocytes of vertebrates [1]. These diseases have an extensive host range and can infect a variety of vertebrates, mainly including humans and induce corresponding infection symptoms. It can occasionally infect domestic animals, as well as various wildlife [3].

*Babesia* and *Theileria* are major tick-borne piroplasm that severely threaten human and animal health, with ixodid ticks as their primary transmission vectors [4]. Globally, 105 *Babesia* and 18 *Theileria* species have been identified. Among them, *Babesia microti*, *B*. *divergens*, *B*. *duncani*, *B*. *venatorum*, *B*. *crassa*-*like*, *B*. *microti-like*, *B*. *divergens-like* and *Theileria luwenshuni* are capable of infecting humans [5][7]. Since the first human babesiosis case was reported in the Federal Republic of Yugoslavia in 1957, thousands of piroplasm infections have been documented worldwide [11]. *Babesia microti* accounts for the vast majority of human infections globally, causes mild or asymptomatic infection including intermittent fever, fatigue, chills, sweats, headache, myalgia and anorexia, with hemolytic anemia, thrombocytopenia and elevated liver enzymes on laboratory testing [12]. The United States is a high-incidence area for babesiosis, with more than 2,000 reported cases annually **Error! Reference source not found.**. *Babesia duncani* is widely distributed in Canada, particularly along the Pacific coast [13]. In Europe, most infections are attributed to *B*. *divergens*, predominantly in asplenic patients [12]. In contrast, human *Theileria* infection is extremely rare, and the first human case of *Theileria luwenshuni* infection was newly reported in Yunnan Province (Southwest China) in 2025 [6].

In addition, rodents and other mammals, such as lagomorphs, rodents, and insectivores, have been identified as reservoirs of several piroplasm [13]. In 2006, *Babesia* sp. A was detected in jackrabbits in the United States [14]. In 2015, *Babesia canis* was detected in bats in Hungary [15]. In 2017, *B*. *vulpes* was detected in foxes in Turkey [16]. In 2023, *B*. *microti* was detected in rodents in Ireland [17]. The same year, *Theileria uilenbergi* and *Theileria luwenshuni* were detected in pet cats and *Theileria uilenbergi* was detected in pet dogs [18].

In China, at least 18 *Babesia* species and 10 *Theileria* species have been reported [6][19][21]. Xinjiang Uygur Autonomous Region (XUAR), Inner Mongolia Autonomous Region (IMAR) and Gansu Province, which together cover 3.2737 million km^2^, are listed as the first, third and seventh largest provincial-level administrative divisions in China [22]. Northern China covers a vast territory with diverse natural landscapes, encompassing multiple landform types including deserts, alpine meadows, forests and wetlands, which support a wide range of vertebrate hosts, such as humans, mammals and reptiles, comprising carnivorous and herbivorous species, as well as abundant tick vectors. This area is rich in terrestrial wildlife resources and hosts unique species such as the Yarkand hare (*Lepus yarkandensis*). In this study, we focused on piroplasm detected in a large-scale sample set collected from northern China, including tick-bitten patients, shepherds, wildlife, pet dogs and pastured livestock.

## Materials and methods

### Ethics statement

This study was reviewed and approved by the Ethics Committee of the First Affiliated Hospital of Shihezi University (Approval number: KJ2025-324-01 and KJ2026-330-02). All participants provided written informed consent. Furthermore, all the protocols, experimentation, and animal manipulation were thoroughly reviewed and approved by the Animal Welfare Committee of Shihezi University (Approval number A2025-691-01). The data used in this study were accessed for research purposes between 01/06/2025 and 31/05/2026. During and after data collection, the authors had access to information that could identify individual participants; however, all identifying information was removed from the analysis dataset and is not included in this manuscript.

### Study area and sample collection

From June 2018 to May 2026, 181 blood samples from tick-bitten patients (n = 93) and shepherds (n = 88), 1,108 visceral samples from wildlife (Rodentia, n = 408; Lagomorpha, n = 152; Even-toed ungulate, n = 9; Carnivora, n = 19; Chiroptera, n = 107; Class Reptilia, n = 425), pet dogs (n = 10) and pastured livestock (horse, n = 28; sheep, n = 35) were collected in the XUAR, IMAR and Gansu Province (shown in Table 1, S1 Table and Fig 1). The species of sampled hosts were identified by morphological characteristics and by genetic markers, including a 650-bp *COX1* gene for reptiles [23] and a 1242-bp *CytB* gene for rodents [24] (S3 Table).

**Fig 1.**
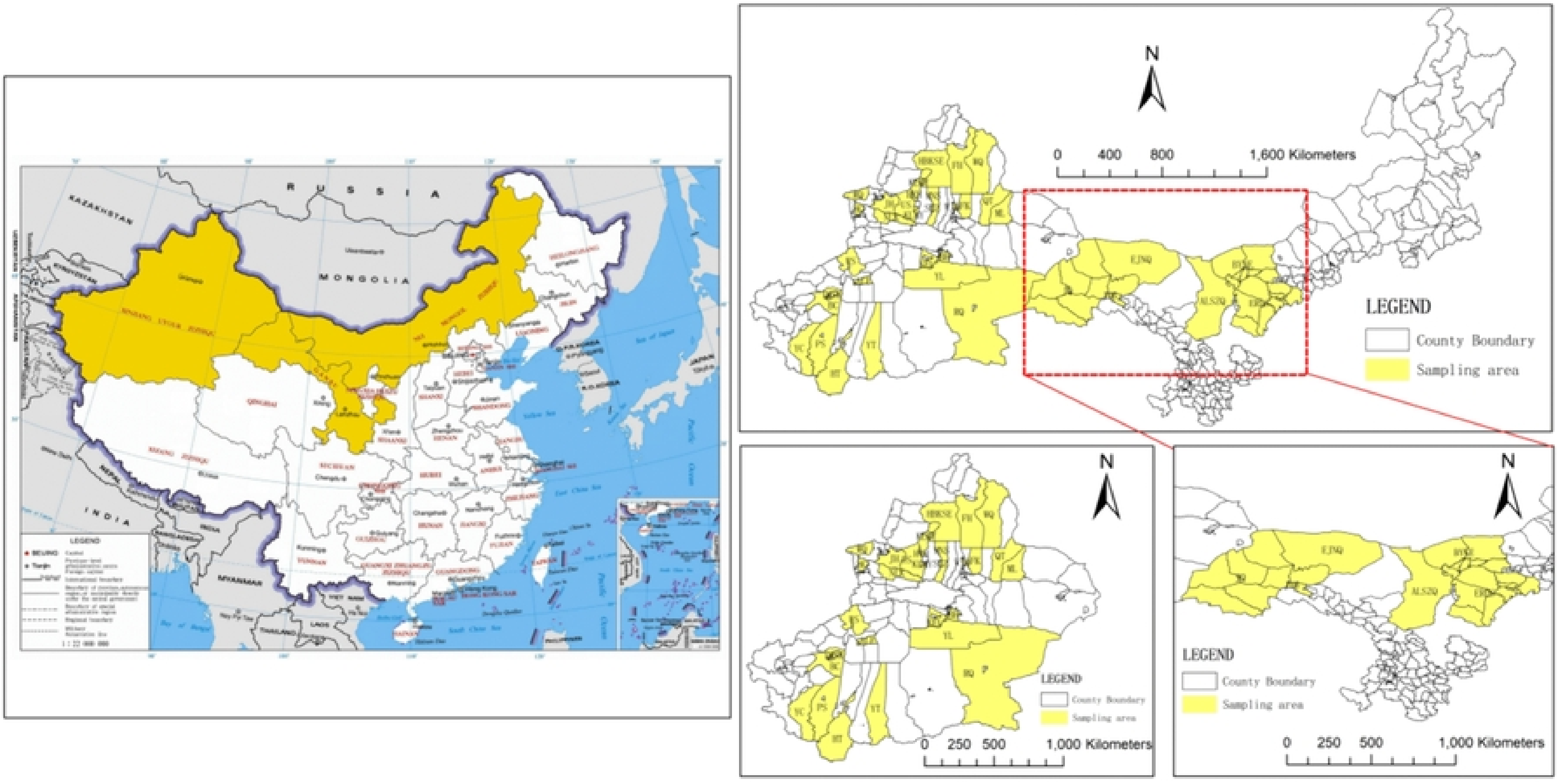
Loci where samples were collected in this study. Geographic distribution of the sampling sites in northern China. Locations of the three provinces/regions sampled (Xinjiang Uygur Autonomous Region, Gansu Province and Inner Mongolia Autonomous Region) shown in yellow. Enlarged views of the sampling counties/cities. County/city codes correspond to those listed in S2 Table. The maps were downloaded from https://www.tianditu.gov.cn/, and the map numbers were GS(2019)1683 and GS(2024)0650.

### Sample treatment and detection

We extracted DNA from each liver sample using the TIANamp Genomic DNA Kit (TIANGEN, Beijing, China), and from blood samples using the Blood Genomic DNA Extraction Kit (Vazyme Biotech Co., Ltd., Nanjing, China), following the manufacturers’ instructions. Then, the DNA quantity was assessed using a NanoDrop 2000 spectrophotometer (Thermo Fisher Scientific, Waltham, MA, USA), and samples with a DNA concentration of at least 30 ng/μL were subjected to further detection. Subsequently, piroplasm species were identified using PCR with different primer sets, targeting an approximately 400-bp fragment of the *18S rRNA* gene [7][25], and partial positive results were validated by amplifying an approximately 1,200-bp fragment of the *cox1* gene [26] (primers and PCR conditions are shown in S3 and S4 Tables). The nPCR products were sequenced to confirm the positive results and by Youkang Biotechnology Co., Ltd. in Urumqi, China. To ensure reproducibility, each PCR-positive product was sequenced in triplicate.

### Nucleotide sequencing and analysis

The obtained sequences were edited and compared to sequences from GenBank using the BLASTn program (http://www.ncbi.nlm.nih.gov/BLAST/). The sequences that served to identify host species were deposited in the GenBank database (*CytB*: PQ450151-PQ450153, PQ450155, PQ450159, PQ450162, PQ451734, PQ451736, OR548119, MF106222; COX1: QB231345, QB242672, QB242716, QB246236). In addition, sequences of 14 *Babesia* species and 5 *Theileria* species from this study were deposited these sequences in the GenBank database (shown in S1 Table). Phylogenetic trees were constructed on the basis of the T92+G+I (Tamura 3-parameter model, gamma distributed with invariant sites) model using the maximum-likelihood method in MEGA 7.0 software (shown in Fig 2 and Fig 3).

**Fig 2.**
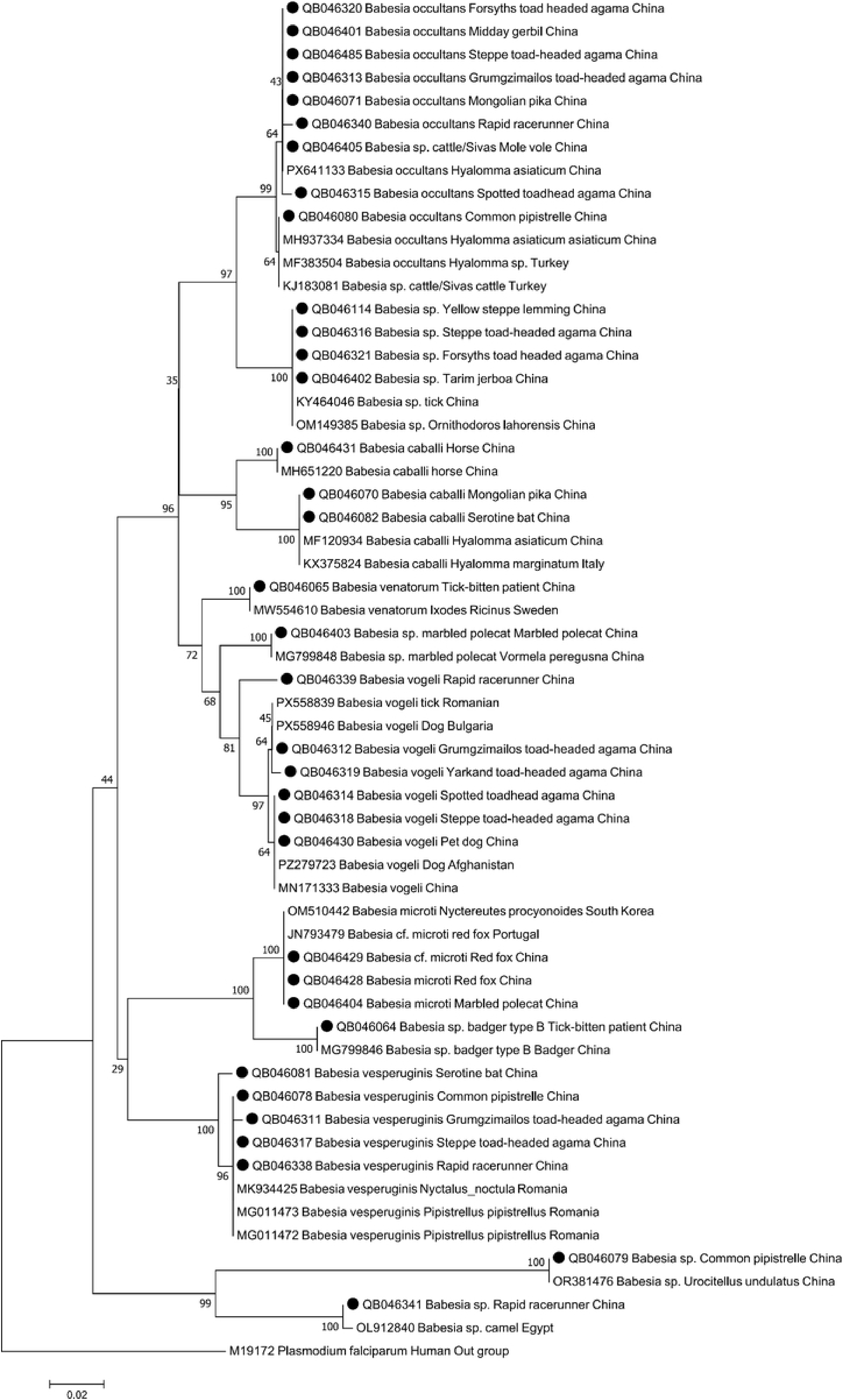
Maximum-likelihood phylogenetic tree of *Babesia* species inferred from an approximately 400-bp fragment of the *18S rRNA* gene, based on the T92+G+I model. Sequences obtained in this study are indicated by filled circles and bold text. *Plasmodium falciparum* was used as the outgroup. Bootstrap values (>50%) are shown at the nodes.

**Fig 3.**
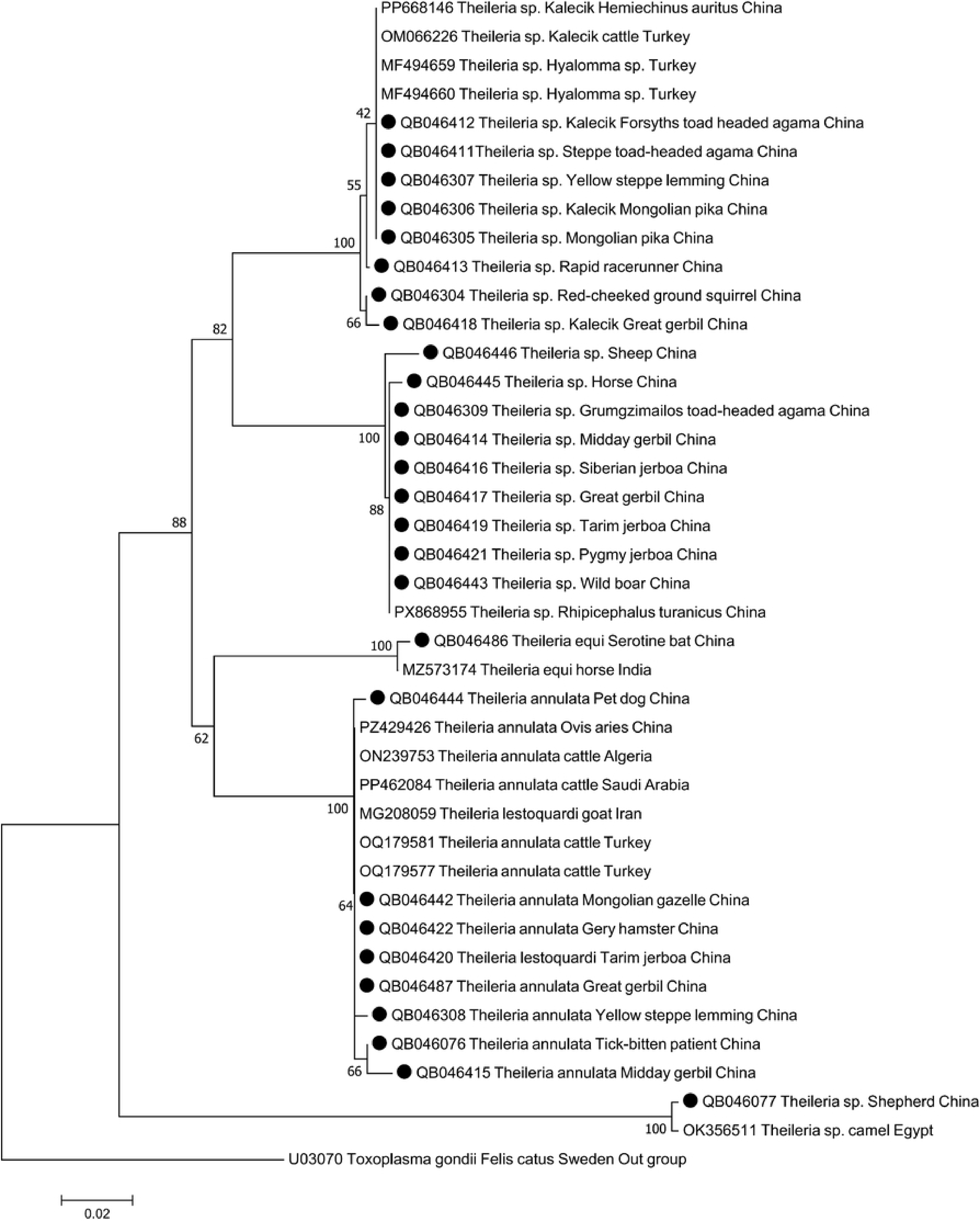
Maximum-likelihood phylogenetic tree of *Theileria* species inferred from an approximately 400-bp fragment of the *18S rRNA* gene, based on the T92+G+I model. Sequences obtained in this study are indicated by filled circles and bold text. *Toxoplasma gondii* was used as the outgroup. Bootstrap values (>50%) are shown at the nodes.

## Results

### Host/vector identification

In this study, 1,362 samples were collected from two classes: Mammalia (Primates, 1 species, n = 181; Chiroptera, 2 species, n = 107; Rodentia, 13 species, n = 408; Lagomorpha, 1 species, n = 152; Perissodactyla, 1 species, n = 28; Artiodactyla, 3 species, n = 42; Carnivora, 4 species, n = 19) and Reptilia (9 species, n = 425), across 35 counties/cities (including two natural reserves) (Table 1, S1 and S2 Tables).

### Piroplasm detection

BLASTn and phylogenetic analysis confirmed 19 distinct piroplasm species, including *Babesia caballi* (n = 10), *Babesia microti* (n = 2), *Babesia* cf. *microti* (n = 1), *Babesia occultans* (n = 24), *Babesia sp.* (n = 15), *Babesia* sp. badger type B (n = 1), *Babesia* sp. cattle/Sivas (n = 1), *Babesia* sp. marbled polecat (n = 1), *Babesia* sp. venatorum (n = 1), *Babesia venatorum* (n = 1), *Babesia vesperuginis* (n = 24), *Babesia vogeli* (n = 18), *Theileria annulata* (n = 23), *Theileria lestoquardi* (n = 1), *Theileria* sp. (n = 64), and *Theileria* sp. Kalecik (n = 4) (shown in Table 1, Fig 2, Fig 3 and S1 Table).

### Prevalence of Piroplasm infection

The overall prevalence of piroplasm infection was 14.02% (191/1,362; 95% CI 12.18-15.87%). Prevalence differed among host orders (Pearson’s χ² = 72.40, df = 7, P < 0.001). Among the eight host groups examined, prevalence was highest in Perissodactyla (13/28, 46.43%; 95% CI 27.96-64.90%) and Carnivora (7/19, 36.84%; 95% CI 15.15-58.53%). It was intermediate in Chiroptera (26/107, 24.30%; 95% CI 16.17-32.43%) and Rodentia (75/408, 18.38%; 95% CI 14.62-22.14%) and even-toed ungulates (6/42, 14.29%; 95% CI 3.70-24.87%), and lowest in Reptilia (44/425, 10.35%; 95% CI 7.46-13.25%) and Lagomorpha (13/152, 8.55%; 95% CI 4.11-13.00%) and shepherds and tick-bitten patients (Primates) (7/181, 3.87%; 95% CI 1.06-6.68%) (shown in Table 1).

Among wildlife, prevalence was significantly higher in Chiroptera than in Lagomorpha (χ² = 12.17, df = 1; P < 0.001) and Reptilia (χ² = 14.55, df = 1; P < 0.001), and significantly higher in Rodentia than in Lagomorpha (χ² = 8.08, df = 1; P < 0.05). In contrast, no significant difference was observed between Chiroptera and Rodentia (χ² = 1.88, df = 1; P > 0.05), between Rodentia and even-toed ungulates (χ² = 0.43, df = 1; P > 0.05), between Lagomorpha and Reptilia (χ² = 0.41, df = 1; P > 0.05), nor between Perissodactyla and Carnivora (χ² = 0.43, df = 1; P > 0.05).

## Discussion

In this study, a broad-spectrum surveillance of piroplasm species was carried out, involving tick-bitten patients (n = 93) and shepherds (n = 88), 1,108 visceral samples of wildlife (31 species) and 10 pet dogs, 63 pastured livestock. Among them, 19 distinct piroplasm species were molecularly confirmed. *Babesia venatorum* (*Babesia* sp. *venatorum*), *Babesia* sp. badger type B, *T*. *annulata* and *Theileria* sp. were detected in blood samples from tick-bitten patients and shepherds. Several records were also documented in wildlife, such as *B*. *occultans* in Mongolian pikas (*Ochotona pallasi*), *T*. *annulata* in yellow steppe lemming (*Eolagurus luteus*), and *B*. *vogeli* in Grum-Gzhimailo’ s toad-headed agama (*Phrynocephalus grumgrzimailoi*), Spotted toadhead agama (*Phrynocephalus guttatus*), Steppe toad-headed agama (*Phrynocephalus frontalis*) and Yarkand toad-headed agama (*Phrynocephalus axillaris*) and Rapid racerunner (*Eremias velox*).

*Babesia* sp. badger type B, phylogenetically clustered with *Babesia microti*, was first detected in Asian badgers in Nilka County (XUAR, China) in 2021 [27]. In present study, with the exception of *B*. *venatorum* in a tick-bitten patient, *Babesia* sp. badger type B was detected in an asymptomatic shepherd in Jinghe County (XUAR, China) [28]. Traditionally, *T*. *annulata*, *B*. *venatorum* and *B*. *microti* were believed to be pathogens to humans. In this study, *Theileria* sp., closely clustered with the uncharacterized *Theileria* strain previously discovered in camels in Turkey, was found in an asymptomatic shepherd. Follow-up investigation showed that the shepherd has relied on camel breeding for at least 20 years. To partially explain his infection, *Theileria* detection in local pastured camels is necessary [6].

Rodents (Mammalia: Rodentia), with more than 2,200 species globally, are considered a major threat to public health as they can act as reservoirs or carriers of several pathogenic microorganisms, including piroplasm [29]. In China, 252 rodent species have been recorded, of which around 50 are endemic to China, such as yellow steppe lemming (*Eolagurus luteus*) and Tarim jerboa (*Dipus deasyi*) [30][31]. Notably, here we documented several new records, such as *Babesia* sp., *T*. *annulata* and *Theileria* sp. in yellow steppe lemming, and *Babesia* sp., *T*. *lestoquardi* and *Theileria* sp. in Tarim jerboa. These findings expand the host range and geographic distribution of *Babesia* and *Theileria* especially in desert and semi-desert regions.

Bats, listed as the second most diverse mammalian order after Rodentia, have garnered significant attention as natural reservoirs of viral, bacterial and parasitic pathogens [32]. Previously, *B*. *vesperuginis* was predominantly detected in various bat species and/or their infesting ticks [33][37]. Additionally, *B*. *canis* in the feces of bats (*Nyctalus noctula*, *Pipistrellus pygmaeus*, *Myotis daubentonii* and *Myotis alcathoe*), and *Babesia crassa* in ixodid ticks (*Ixodes vespertilionis* and *Ixodes simplex*) infesting bats, was accidentally detected [15][38]. In the present study, *B*. *vesperuginis*, *B*. *occultans*, *B*. *caballi* and *Babesia* sp. in common pipistrelle (*Pipistrellus pipistrellus*) and serotine bats (*Eptesicus serotinus*) were found. Notably, *B*. *caballi* and *B*. *occultans* have been widely documented in livestock and their ectoparasitic ticks in XUAR, which implies the possibility of *Babesia* spillover from domestic animals to bats.

Pikas (Lagomorpha: Ochotonidae) are small, rabbit-like mammals, which belong to the genus *Ochotona*, including 30 species worldwide. Among these, Mongolian pika is confined to plateau-steppe and talus habitats in a small area of China, Mongolia, and Russia [39][40]. Previously, piroplasm detection in pikas was rarely reported. In this study, *B*. *occultans*, *B*. *caballi*, *Theileria* sp. Kalecik and *Theileria* sp. were detected in Mongolian pikas in Beita Mountain (on the China-Mongolia borders). After our traceback of investigation, more than 30 wild mammals [e.g. long-eared hedgehog (*Hemiechinus auritus*)] and pastured livestock inhabit together. Previously, *Theileria* sp. Kalecik in long-eared hedgehog, and *B*. *occultans* in various ruminants and equines were prevalent especially in China and its adjacent countries. This finding suggests that piroplasm surveillance should cover local pikas, other wildlife and pastured livestock [13][41].

Reptiles are the natural reservoirs for a wide variety of haemoprotozoans [42]. Apicomplexan blood parasites, including an unidentified *Sauroplasma*-like piroplasm, *Hepatozoon ameivae*, and some haemosporidians (e.g. the genera of *Plasmodium*, *Garnia*, *Fallisia* and *Saurocytozoon*), were morphologically observed after surveying 330 lizards (19 species) in Central Amazonia [43]. In this study, *B*. *occultans*, *B*. *vesperuginis*, *B*. *vogeli*, *Babesia* sp., *Theileria* sp. Kalecik and *Theileria* sp. were found in lizards (6 species, shown in S1 Table) with a prevalence of 10.35% (44/425). In China, 694 mammal species, belonging to 12 orders, 58 families and 256 genera, and 511 reptile species, belonging to 3 orders, 35 families and 135 genera, have been recorded [44][45]. In this study, only 2 orders (10 families, 35 species) were examined. To find more piroplasm, our future work will detect them in a broader range of hosts.

### Conclusions

This study investigated piroplasm infections in 1,181 visceral animal samples (107 bats, 152 pikas, 408 wild rodents, 425 reptiles, 5 marbled polecats, 3 Mongolian gazelles, 4 wild boars, 3 red foxes, 1 Asian badger, 10 pet dogs, 35 sheep and 28 horses), and 181 blood samples from tick-bitten patients and shepherds. All samples were originated from 35 counties and cities (including two protected areas) in the XUAR, IMAR and Gansu Province. A total of 19 distinct piroplasm species were molecularly confirmed. *B*. *venatorum* (*Babesia* sp. *venatorum*), *Babesia* sp. badger type B, *T*. *annulata* and *Theileria* sp. were detected in shepherds and tick-bitten patients. Several piroplasm species were newly recorded especially in endemic animals, such as *Babesia* sp., *T*. *annulata* and *Theileria* sp. in yellow steppe lemming, *Babesia* sp., *T*. *lestoquardi* and *Theileria* sp. in Tarim jerboa, *B*. *occultans* in Mongolian pikas, *B*. *vogeli* in lizards (Grum-Gzhimailo’ s toad-headed agama, Spotted toadhead agama, Steppe toad-headed agama, Yarkand toad-headed agama and Rapid racerunner), *Theileria* sp. in pygmy jerboa (*Alactagulus pygmaeus*), *Babesia* sp. cattle/Sivas in mole vole (*Ellobius talpinus*) and *T*. *annulata* in grey hamster (*Cricetulus migratorius*). These findings expand the known host range and geographic distribution of piroplasm especially in the arid regions.

### Funding

WT and YW were supported by the Key Scientific & Technological Project of XPCC (2025AA018) and the Science & Technology Innovation Team Project of TIANSHAN Elite (2023TSYCTD0020).

## Data availability

All sequence data generated in this study have been deposited in GenBank (accession numbers are provided in S1 Table). All other relevant data are within the paper and its Supporting information files.

## Supporting information

**S1 Table. Sources of the samples in this study and prevalence of piroplasm species.**

**S2 Table. Sample collection sites in this study.**

**S3 Table. Primers used in this study.** The genetic markers used for species identification were as follows: *CytB* for rodent species; *COX1* for reptile species; *18S rRNA* and *cox1* for piroplasm species.

**S4 Table. PCR reaction conditions used in this study.**

